# Isolation and characterization of rat peripheral blood neutrophils: a model between mouse and human

**DOI:** 10.64898/2026.12.01.770472

**Authors:** Ulrike Abu Abed, Michael Mülleder, Kathrin Textoris-Taube, Volker Brinkmann, Alessandro Foti

**Affiliations:** Microscopy Core Facility, Max Planck Institute for Infection Biology, Berlin, Germany; Core Facility High-Throughput Mass Spectrometry, Charité – Universitätsmedizin Berlin, corporate member of Freie Universität Berlin and Humboldt-Universität zu Berlin, Charitéplatz 1, Berlin, Germany; Department of Biochemistry and Core Facility High-Throughput Mass Spectrometry, Charité – Universitätsmedizin Berlin, Berlin, Germany; Department of Cellular Microbiology, Max Planck Institute for Infection Biology, Berlin, Germany

**Keywords:** neutrophil, rat, myeloperoxidase, hypohalous acids, α-defensins, protein halogenation, neutrophil extracellular traps, proteomics

## Abstract

Immunological research relies heavily on mouse models, yet mice lack molecules and functions present in humans, and murine findings do not always translate. The divergence is clear in neutrophil biology, where mice lack α-defensins, among the most abundant proteins of human neutrophils, express only 20–50% of human myeloperoxidase (MPO), produce less reactive oxygen species, form neutrophil extracellular traps (NETs) with different dynamics, and kill *Candida albicans* inefficiently, phenocopying MPO-deficient human cells. Rats express α-defensins (NP-1, NP-2 and NP-4) and are candidate models for processes depending on MPO-derived oxidants and their protein substrates, yet rat neutrophils remain uncharacterized and purification protocols inconsistent. Here we establish the rat as a tractable neutrophil model. We benchmarked isolation strategies and developed a two-step Percoll protocol yielding 84% neutrophils without pre-activation, compatible with live-cell imaging. Purified cells mounted a sustained oxidative burst, generated hypohalous acids on challenge with *C. albicans* and *Staphylococcus aureus*, released NETs and killed *S. aureus* NOX2-dependently. Comparative proteomics placed the rat between mouse and human, combining a rodent-like proteome with the α-defensins mice lack. Open-modification searching of *C. albicans*-stimulated cells identified rat α-defensins as the dominant chlorinated species, recapitulating our previous human findings. We propose rat neutrophils as a more human-like model.

## Introduction

The mouse is the default model of mammalian immunology, largely for practical reasons. Strains are numerous, reagents abundant, and essentially any gene can be deleted or tagged with modest effort. Many concepts established in the mouse have since been adopted as general principles, yet several have proved not to transfer unconditionally to the human immune system (1). The rat, the preferred rodent of an earlier generation of immunologists, was displaced by convenience rather than fidelity, even though it shares with humans immunological features that the mouse lacks, including MHC class II and transient Foxp3 expression by activated effector T cells (1).

Neutrophils are the most abundant leukocyte in human blood and the first cells recruited to sites of infection. Their antimicrobial arsenal includes phagocytosis, the release of neutrophil extracellular traps (NETs) and the production of reactive oxygen species (ROS) by the NADPH oxidase NOX2. Superoxide dismutates to hydrogen peroxide, which myeloperoxidase (MPO) uses to oxidize halide and pseudohalide ions into hypohalous acids (HOX), principally hypochlorous acid (HOCl). HOX are the most reactive oxidants that neutrophils produce, and MPO activity is also required, together with NOX2-derived ROS, for the release of NETs (2–6).

In neutrophil biology the gap between mouse and human is clear (7, 8). Neutrophils constitute 50–70% of circulating leukocytes in humans but only 10–30% in mice, and the two species differ in nuclear morphology, surface markers, Fc receptors, chemokine systems, ROS formation, granule composition and NET dynamics. Murine neutrophils lack α-defensins altogether, peptides that constitute nearly half of the protein content of the human azurophilic granule (7, 9, 10). Depending on strain, mouse neutrophils express only 20–50% of the MPO present in human cells and mount a two- to four-fold weaker NADPH oxidase response, and so generate correspondingly less HOCl. Murine neutrophils therefore kill *Candida albicans* poorly and fail to prevent hyphal formation, behaving much as MPO-deficient human neutrophils do (7).

This MPO-dependent chemistry is also among the least well understood. Because HOX react rapidly with amino acid side chains, their action is not confined to microbial targets. MPO-derived hypohalous acids modify host proteins within the neutrophil itself, generating a defined haloproteome rather than indiscriminate oxidative damage. The clearest example is tyrosine halogenation of the human α-defensins HNP1-3, which converts them from antimicrobials into potent immunomodulators (11).

The rat has long been central to mammalian physiology, pharmacology and toxicology, supports models of sepsis and acute lung injury in which neutrophils are prominent, and its size permits serial blood sampling and larger cell yields than the mouse. Rat transgenesis, long the decisive bottleneck, is now tractable with CRISPR-based approaches (12). Critically, rat neutrophils contain α-defensins, the rat neutrophil peptides NP-1, NP-2 and NP-4 (13, 14), which the mouse lacks entirely. Yet rat neutrophil biology has received little molecular attention. No commercial isolation kit is available for the species, published protocols differ widely in purity and yield, and no systematic proteomic comparison with mouse and human has been reported. Here we address this gap: we benchmarked isolation strategies side by side and established a reproducible purification protocol for rat peripheral blood neutrophils, then characterized their oxidative output, NET release and capacity to kill *Staphylococcus aureus*, and used live-cell imaging to resolve HOX production during phagocytosis. Finally, we compared the rat neutrophil proteome with matched mouse and human datasets and asked which endogenous proteins rat neutrophils halogenate when stimulated with a physiological target. Our results define the rat as a promising neutrophil model.

## Results

### Optimization of a purification protocol for rat peripheral blood neutrophils

Neutrophil isolation protocols are not readily transferable between species, because blood cell density, erythrocyte fragility and granulocyte buoyancy differ. Protocols established for mouse or human blood therefore perform poorly on rat blood, and no commercial negative-selection or magnetic separation kit is currently available for rat neutrophils. We compared multiple isolation strategies side by side (Table 1), scoring each for granulocyte purity, yield per milliliter of whole blood, erythrocyte contamination, viability and spontaneous activation. Dextran sedimentation, single-step gradient media and commercial mouse kits adapted to rat blood gave low purity, poor yield and substantial erythrocyte contamination, whereas discontinuous Percoll gradients adapted from mouse protocols (15) performed best after species-specific optimization of the gradient densities. Hypotonic lysis, routinely used to remove residual erythrocytes from mouse and human preparations, was retained in the final protocol as a brief step on ice (Table 1).

**Table 1.** Comparison of methods for neutrophil isolation from rat EDTA blood.

| **Method** | **Separation principle** | **Neutrophils (%)** | **Major contaminants** | **Processing time (h)** | **Pre-activation<sup>a</sup>** | **Suitable for live-cell imaging** |
|---|---|---|---|---|---|---|
| Lympholyte over Percoll (69%/78%) | Density gradient | ~40 | Monocytes (~60%) | >4 | High | No |
| Pancoll rat (1.091 g/ml) ± Percoll (69%/78% or 86%) | Density gradient | 11–20 | Eosinophils (~13%), erythrocytes | >4 | High | No |
| Polymorphprep (1.113 g/ml) | Density gradient | ~17 | Erythrocytes | 2–4 | Moderate | No |
| Histopaque 1119 / Monopoly 1114 | Density gradient | n.r.<sup>b</sup> | n.a. | n.a. | n.a. | No |
| Dextran sedimentation + Optiprep (reduced osmolarity) | Sedimentation + density gradient | n.d.<sup>c</sup> | Eosinophils (up to ~30%) | 2–4 | Moderate | No |
| Immunomagnetic positive selection (anti-granulocyte RP1–APC) | Antibody capture | n.d.<sup>c</sup> | Monocytes | ~5 | High | No<sup>d</sup> |
| Immunomagnetic negative selection, depletion cocktail without CD49d/CD68/CD14/CD11a | Antibody depletion | n.d.<sup>c</sup> | Monocytes | ~5 | High | No |
| Immunomagnetic negative selection, depletion cocktail with CD49d/CD68/CD14/CD11a | Antibody depletion | ~90 | None detected | ~5 | High | No<sup>e</sup> |
| Two-layer Percoll, 69% (iso-osmotic) over 86% (iso-osmotic) | Density gradient | n.r.<sup>b</sup> | Erythrocytes, mononuclear cells | ~2 | n.a. | No |
| Two-layer Percoll, 69% (iso-osmotic) over 86% (hyperosmotic) | Density gradient | 80–85 | Eosinophils (~11%), other leukocytes (~4%) | ~2 | Low | Yes |

<sup>a</sup> Graded from the proportion of unstimulated cells showing nuclear decondensation, spontaneous NET release or apoptotic morphology after isolation: Low, predominantly lobulated nuclei; Moderate, decondensation without substantial NET release; High, frequent spontaneous NETs and/or 40–50% apoptosis.
<sup>b</sup> n.r., not recovered — insufficient cells for differential counting.
<sup>c</sup> n.d., not determined — enrichment was observed but not quantified by differential count.
<sup>d</sup> Neutrophils phagocytose the magnetic beads, and the APC conjugate is detectable in brightfield and in the 633 nm channel, precluding fluorescence imaging.
<sup>e</sup> Highest purity achieved, but at the cost of up to 50% of the neutrophil yield through depletion of a CD49d<sup>+</sup> neutrophil subset; cells show membrane blebbing.

In the optimized procedure, EDTA-anticoagulated rat blood is diluted 1:1 in 0.9% NaCl and layered onto a two-step Percoll gradient of 69% (stock A, isotonic) over 86–89% (stock B, hypertonic) Percoll. After centrifugation at 700 × g for 40 min without brake, mononuclear cells remain at the plasma/69% interface, erythrocytes pellet, and granulocytes resolve as a discrete band at the 69%/86–89% interface. The harvested granulocyte fraction is then subjected to a brief hypotonic lysis with NH_4_Cl on ice for 5 s to remove residual erythrocytes. Differential counts on May-Grünwald-Giemsa-stained cytospins across independent preparations gave 84% neutrophils and 11% eosinophils, with the remainder comprising mononuclear cells and residual erythrocytes (Fig. 1a-c). Purified cells displayed the ring-shaped to band-shaped nuclei characteristic of rat neutrophils and intact, well-defined cytoplasmic granules, and eosinophils were readily distinguished by their large, strongly eosinophilic granules (Fig. 1c). By contrast, immunomagnetic positive selection was unsuitable for downstream assays because neutrophils phagocytosed the magnetic beads (Fig. 1d; Table 1). Cells remained unprimed after isolation. Resting preparations retained a lobulated nucleus and showed little spontaneous chromatin decondensation or NET release, and the cells readily phagocytosed *C. albicans* (Fig. 1e). Viability was 85% at 2 h by manual counting of intact cells versus cells showing apoptotic or NET morphology.

**Figure 1.**
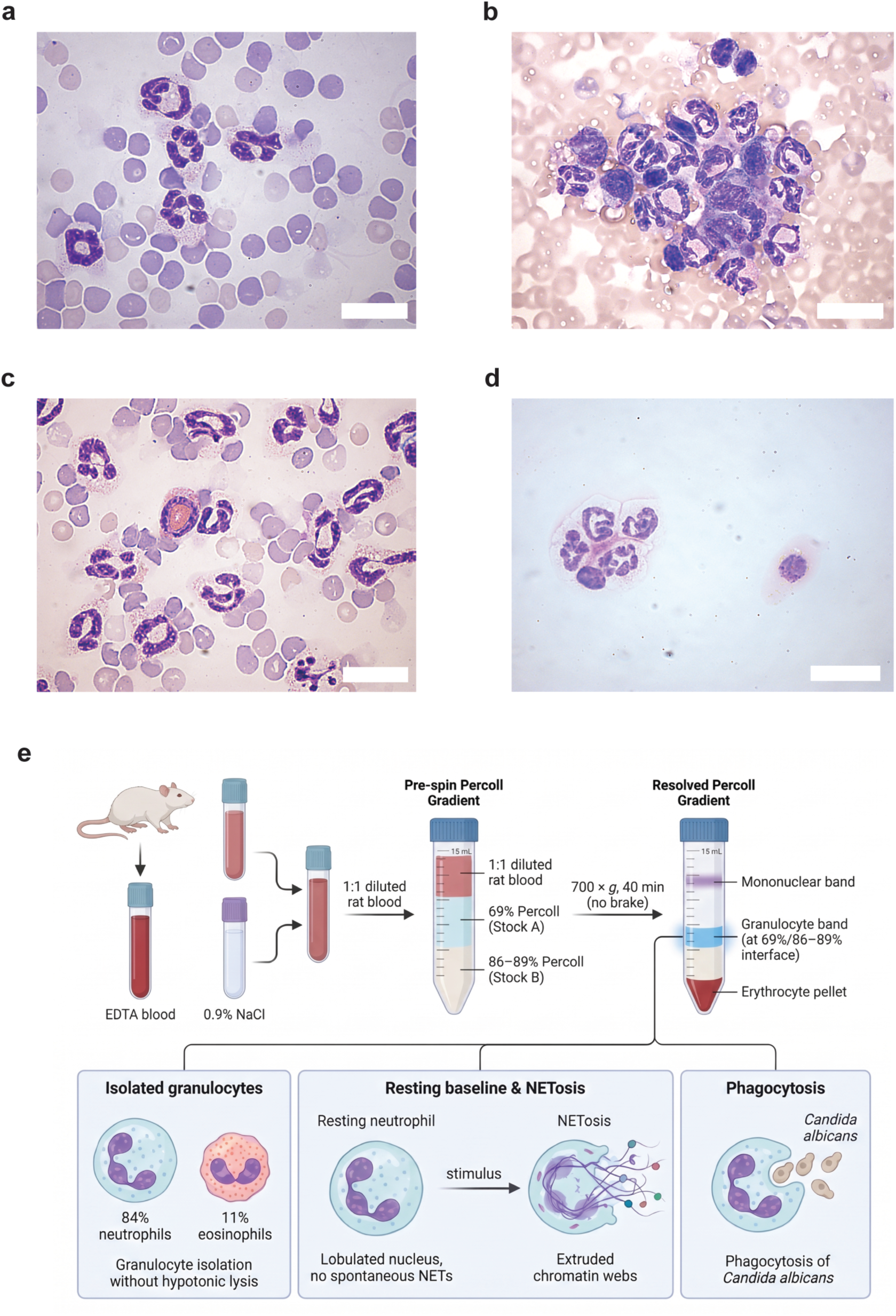
Purification of neutrophils from rat peripheral blood. (a-c) Representative May-Grünwald-Giemsa-stained cytospins of granulocytes purified from rat peripheral blood by discontinuous Percoll gradient centrifugation. Neutrophils display the ring-shaped to band-shaped nuclei characteristic of the species and intact cytoplasmic granules. (d) Granulocytes isolated by immunomagnetic positive selection. Scale bar, 20 µm. Differential counts were performed on 3 independent preparations from 4 animals. (e) Schematic of the optimized isolation protocol and of the downstream assays. EDTA-anticoagulated rat blood is diluted 1:1 in 0.9% NaCl and layered onto a two-step Percoll gradient of 69% (stock A, isotonic) over 86–89% (stock B, hypertonic) Percoll. After centrifugation at 700 × g for 40 min without brake, mononuclear cells remain at the upper interface, erythrocytes pellet, and granulocytes band at the 69%/86– 89% interface. Residual erythrocytes are removed from the harvested fraction by brief hypotonic lysis on ice. The harvested fraction contains 84% neutrophils and 11% eosinophils. Purified cells retain a lobulated nucleus and release few NETs spontaneously, extrude chromatin webs after stimulation, and phagocytose *Candida albicans*. Created with BioRender.

### Rat neutrophils generate reactive oxygen species and hypohalous acids

We next benchmarked the oxidative output of purified rat neutrophils. Total ROS production was measured by luminol-enhanced chemiluminescence after stimulation with PMA, in the presence or absence of exogenous horseradish peroxidase (HRP). Rat neutrophils responded to PMA with a reproducible burst that peaked around 10 min and resolved within 60–80 min (Fig. 2a). The signal was, however, strongly dependent on exogenous HRP. PMA alone produced a modest response (peak ∼800 RLU), which increased roughly four-fold upon HRP addition (peak ∼3,700 RLU). Human neutrophils processed in parallel produced a burst of comparable kinetics but ∼seven-fold greater amplitude (peak ∼25,000 RLU) and, in contrast to rat cells, generated most of this signal without exogenous peroxidase (Fig. 2b).

**Figure 2.**
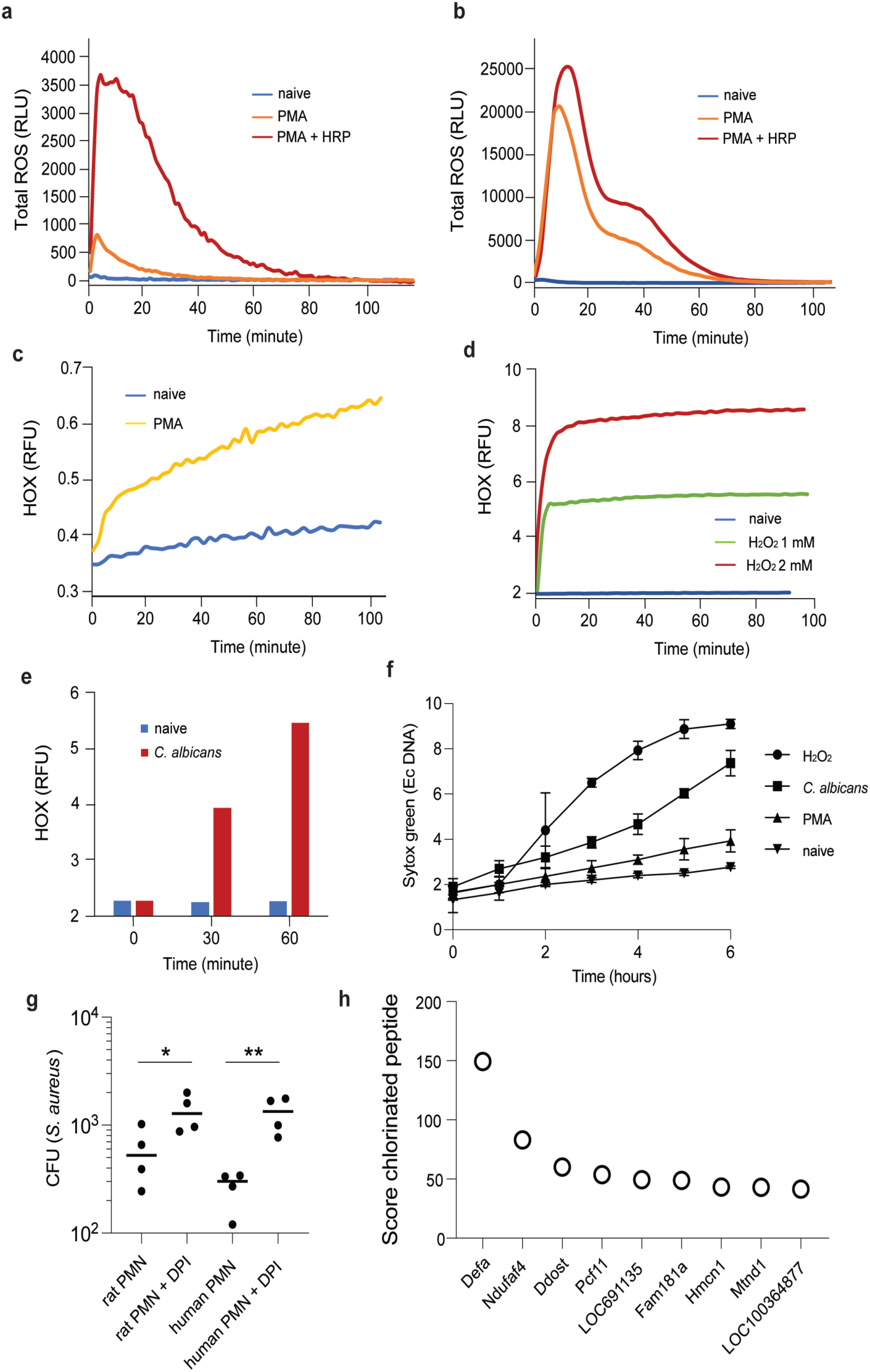
Oxidative output, NET release and antimicrobial activity of rat neutrophils. (a) Representative experiment of total ROS production by purified rat neutrophils measured by luminol-enhanced chemiluminescence after stimulation with PMA (50 nM), with or without exogenous horseradish peroxidase (HRP, 2.5 U/ml), compared with unstimulated cells (naive). (b) Representative experiment of total ROS production by human peripheral blood neutrophils. (c) Representative experiment of hypohalous acid (HOX) formation by rat neutrophils stimulated with PMA (50 nM), detected with the HOX-sensitive probe 3’-(p-aminophenyl)-fluorescein (APF, 5 µM). (d) Representative experiment of HOX formation by rat neutrophils supplied with exogenous H_2_O_2_ at 1 mM and 2 mM, measured by APF fluorescence. (e) Representative experiment of HOX formation by rat neutrophils challenged with *C. albicans* (MOI 5), measured by APF fluorescence at 0, 30 and 60 min. (f) NET release by rat neutrophils stimulated with H_2_O_2_ (1 mM), *C. albicans* (MOI 10) or PMA (50 nM), quantified over 6 h as extracellular DNA using the cell-impermeant dye SYTOX Green. (g) Killing of *S. aureus* by rat and human neutrophils. Cells were infected at MOI 5 and surviving bacteria enumerated as CFU after 60 min, in the presence or absence of the NADPH oxidase inhibitor diphenyleneiodonium (DPI, 1 µM). Each symbol represents one independent experiment (n = 4) and horizontal bars indicate the median. *P < 0.05, **P < 0.01, one-way ANOVA with Tukey’s multiple-comparison test. (h) Chlorinated peptides identified by open-modification searching of rat neutrophils stimulated with *C. albicans*, ranked by Andromeda score. Data in a-e and h are representative of 3 independent experiments.

To determine whether rat neutrophils produce hypohalous acids, we used the HOX-sensitive reporter 3’-(p-aminophenyl)-fluorescein (APF), as in our previous analysis of the human haloproteome (11). PMA stimulation drove a slow, progressive rise in APF fluorescence over 100 min (from 0.35 to 0.64 RFU) that clearly exceeded the drift of unstimulated cells (0.35 to 0.42 RFU) (Fig. 2c). Supplying H_2_O_2_ directly bypassed the oxidase and revealed the full peroxidase capacity of the cells. H_2_O_2_ at 1 mM and 2 mM produced an immediate, saturating APF signal within ∼5 min, reaching 5.5 and 8.5 RFU respectively, while unstimulated cells remained flat (Fig. 2d). Rat neutrophils are therefore not limited in their capacity to convert H_2_O_2_ into HOX, but rather in the H_2_O_2_ flux their endogenous peroxidase can process. Consistent with this, challenge with *C. albicans* increased the APF signal from 2.25 RFU at baseline to 3.9 RFU at 30 min and 5.5 RFU at 60 min, whereas unstimulated cells remained unchanged (Fig. 2e).

### Rat neutrophils release NETs and kill *S. aureus* through a NOX2-dependent pathway

We quantified NET release as extracellular DNA using the cell-impermeant dye SYTOX Green over a 6 h time course (Fig. 2f). H_2_O_2_ was the most potent stimulus, driving a steady increase that plateaued at ∼9-fold over baseline by 5–6 h. *C. albicans* induced a slower but sustained response reaching ∼7-fold by 6 h. PMA, the canonical NET stimulus for human neutrophils, was comparatively weak in rat cells (∼4-fold), only modestly above unstimulated controls (∼3-fold). The stimulus hierarchy in rat neutrophils thus differs from that of human cells, with oxidant and microbial challenge outperforming direct PKC activation, in line with the limited HOX output observed after PMA alone (Fig. 2c).

To test whether these oxidative effectors translate into antimicrobial activity, we performed CFU-based killing assays against *S. aureus* (Fig. 2g). Rat neutrophils reduced bacterial recovery to ∼5.5 × 10^2^ CFU, and inhibition of the NADPH oxidase with diphenyleneiodonium (DPI) increased survival ∼2.4-fold to ∼1.3 × 10^3^ CFU (P < 0.05, n = 4). Human neutrophils assayed in parallel were somewhat more efficient (∼3 × 10^2^ CFU) and showed a larger DPI-sensitive component, with survival rising ∼4.5-fold to ∼1.4 × 10^3^ CFU (P < 0.01, n = 4). Oxidative killing of *S. aureus* is therefore conserved in rat neutrophils, with a quantitatively smaller NOX2-dependent contribution than in human cells.

### Stimulated rat neutrophils chlorinate α-defensins

Having established that rat neutrophils produce HOX, we asked which endogenous proteins they halogenate. Open-modification searching of neutrophils stimulated with *C. albicans* identified chlorinated peptides on a discrete set of proteins (Fig. 2h). The highest-scoring chlorinated peptide by a wide margin mapped to Defa, the rat α-defensin locus (score ∼150), followed by Ndufa4 (∼83) and a tail of lower-scoring hits including Ddost, Pcf11, LOC691135, Fam181a, Hmcn1, Mthfd1 and LOC100364877. The dominance of α-defensins among chlorinated species mirrors our previous findings in human neutrophils (11), where MPO-derived hypohalous acids selectively halogenate HNP1-3 at tyrosine residues, and establishes that this modification is not a peculiarity of the human system but is recapitulated in the rat by the orthologous rat neutrophil peptides.

### Granule organization, phagocytosis and NET release in live rat neutrophils

Confocal immunofluorescence of unstimulated rat neutrophils confirmed that purified cells retain the expected subcellular architecture (Fig. 3a). Hoechst staining revealed the ring-shaped nucleus typical of the species, MPO showed the punctate, perinuclear distribution expected of azurophilic granules, and the rat α-defensin NP-1 localized to discrete granular structures largely distinct from the nuclear compartment. After phagocytosis of *S. aureus*, cells spread and flattened, ingested bacteria appeared as Hoechst-positive puncta within the cell body, and both MPO and NP-1 redistributed to the periphery of bacteria-containing vacuoles, consistent with granule fusion to the phagosome (Fig. 3b).

**Figure 3.**
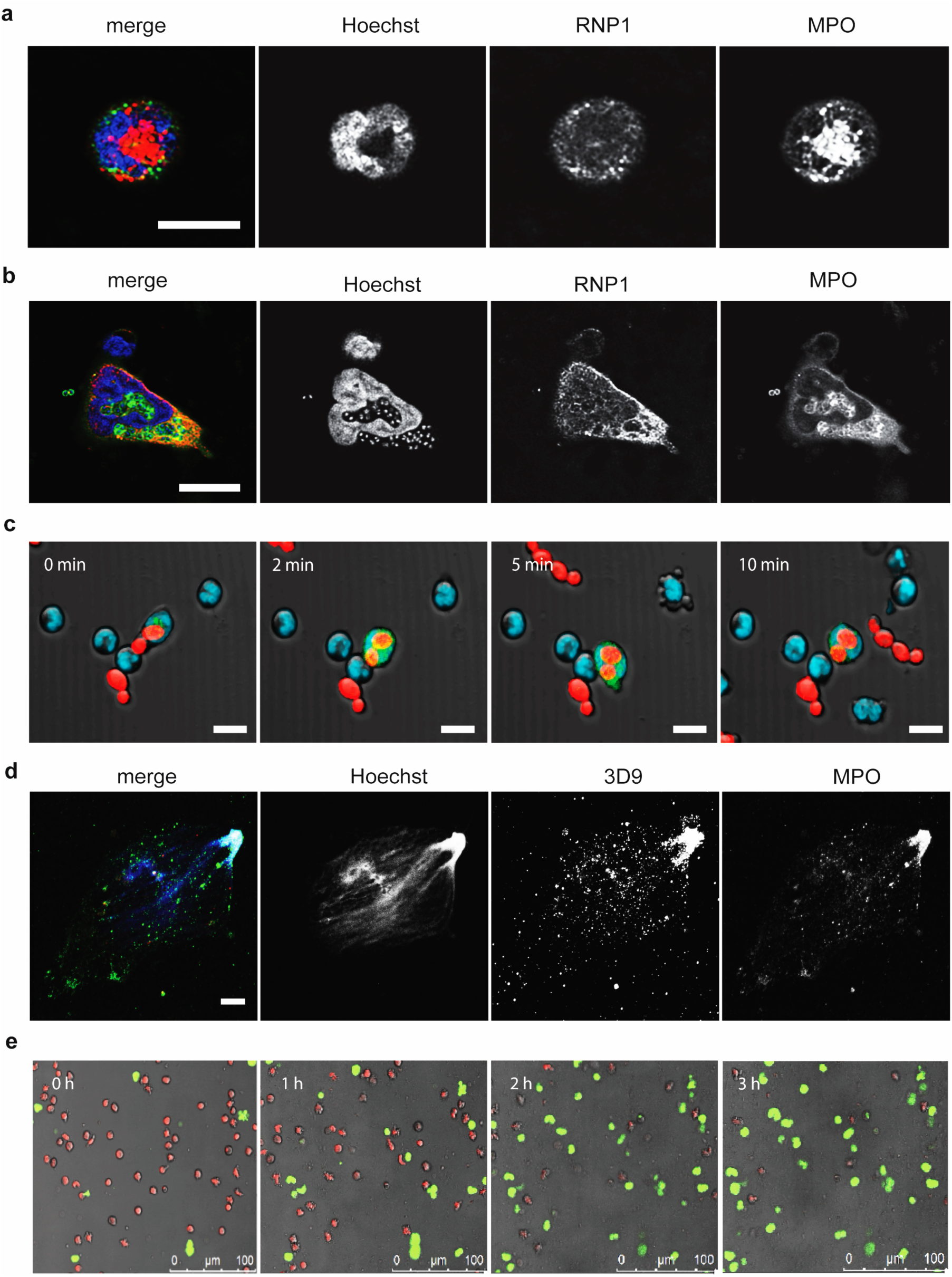
Granule organization, phagocytosis and NET release in rat neutrophils. (a) Confocal immunofluorescence of unstimulated rat neutrophils stained for DNA (Hoechst), the rat α-defensin NP-1 and myeloperoxidase (MPO). The merged image shows the ring-shaped nucleus (blue), NP-1 (green) and MPO (red). Scale bar, 5 µm. (b) Rat neutrophils 60 min after challenge with *S. aureus* (MOI 10), stained as in (a). Ingested bacteria appear as Hoechst-positive puncta within the cell, and MPO and NP-1 concentrate around bacteria-containing vacuoles. Scale bar, 5 µm. (c) Stills from live-cell imaging of rat neutrophils challenged with *C. albicans* (MOI 5) in the presence of APF (5 µM). Neutrophils nuclei are shown in light blue (Hoechst), HOX production (APF) in green and *C. albicans* in red (RFP). Minutes after addition of fungi are indicated. Scale bars, 5 µm. (d) Stills from live-cell imaging of NET release by rat neutrophils stimulated with *S. aureus* (MOI 10) in the presence of SYTOX Green, which labels extracellular and decondensed DNA (green). Hours after stimulation are indicated. Scale bars, 100 µm. Images are representative of 3 independent experiments.

Live imaging of rat neutrophils challenged with *C. albicans* in the presence of APF captured HOX generation in real time (Fig. 3c). Within 2 min of contact, APF fluorescence accumulated in neutrophils engaged with yeast, and by 5–10 min the signal localized to the regions of fungal contact and to internalized particles, with additional cells recruited to the cluster over the imaging window. HOX production in rat neutrophils is thus rapid, phagocytosis-coupled and spatially restricted to the site of pathogen contact. SYTOX Green imaging of rat neutrophils stimulated with *S. aureus* documented the progression of NET formation over 3 h (Fig. 3d). Few cells were SYTOX-positive at the start of imaging, the number of permeabilized, chromatin-releasing cells increased steadily from 1 h onwards, and by 3 h a substantial proportion of the field had released decondensed chromatin. Quantification of these movies gave a time to first NET release of 60 min and 80% NETting cells at 3 h.

### The rat neutrophil proteome occupies an intermediate position between mouse and human

To place rat neutrophils relative to the two established models, we compared their proteome with that of human peripheral blood neutrophils and casein-elicited mouse peritoneal neutrophils by data-independent acquisition (DIA) proteomics, analyzing two independent preparations per species that passed quality control (see Methods). After removal of non-neutrophil proteins, we retained 2,922 and 2,412 protein groups for human, 4,884 and 4,741 for mouse and 4,021 and 2,705 for rat (Fig. 4b). Rank-abundance profiles revealed a marked difference in how the three species allocate their protein mass (Fig. 4a). The human proteome is dominated by azurophilic granule effectors, with DEFA1/3 ranked first, S100A8 second, PRTN3 third and MPO fourth, followed by LTF (#7) and ELANE (#10). In mouse, histones occupy the top of the distribution, followed by S100a9 (#4), Mpo (#6), Chil3, Ltf (#8) and Lyz2 (#10). In rat, S100a9 and S100a8 rank first and second, Mpo fifth, Lyz1 (#7) and Ctsg (#10), so that MPO ranks among the most abundant neutrophil proteins in all three species (#4 in human, #6 in mouse and #5 in rat).

**Figure 4.**
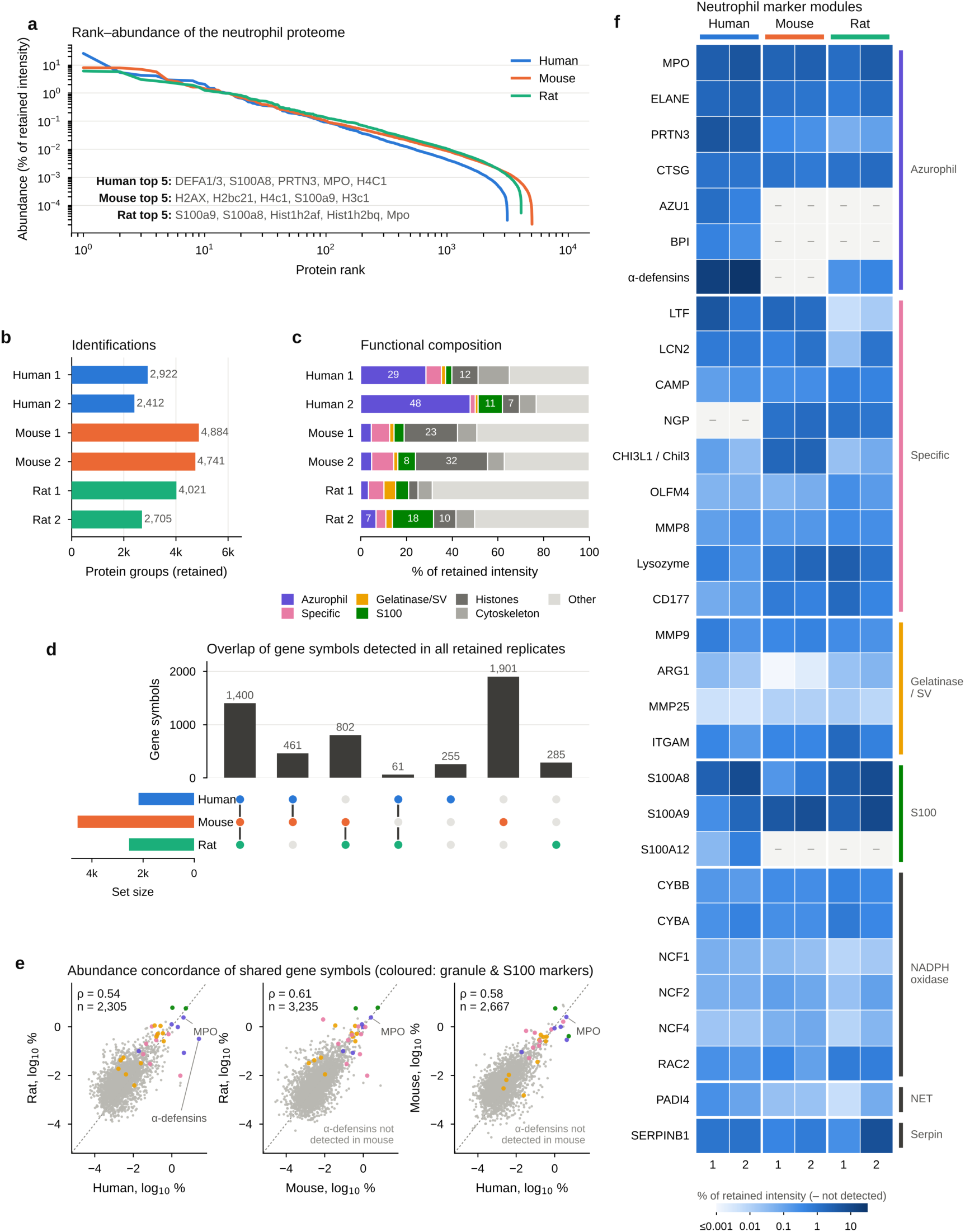
The rat neutrophil proteome compared with mouse and human. Neutrophils were analyzed by DIA proteomics. (a) Rank-abundance distributions of the human, mouse and rat neutrophil proteomes. Each gene symbol is plotted as its mean percentage of retained intensity across the two preparations (log10), with zero assigned where it was not detected, against its abundance rank. The five most abundant proteins of each species are listed. (b) Number of protein groups retained in each preparation. (c) Share of retained protein intensity contributed by curated neutrophil functional modules in each preparation. Values of 6% or more are labelled for the azurophilic, S100 and histone modules. “Other” comprises all retained proteins not assigned to a module. (d) UpSet plot of gene symbols detected in both preparations of each species. Bars show the size of each intersection, the connected dots below indicate the species in that intersection, and the horizontal bars show the total per species. The union across all three species is 5,165 symbols. (e) Quantitative concordance between species for gene symbols detected in both members of each pair. Left, rat versus human. Middle, rat versus mouse. Right, mouse versus human. Axes show log10 mean percentage intensity, and Spearman rho and the number of shared gene symbols are indicated. Granule and S100 proteins are colored by functional module as in (c), and MPO and the α-defensins are labelled. The α-defensins are summed into a single entry per species. The dashed line indicates identity. (f) Abundance of canonical neutrophil effectors in each preparation, grouped by granule compartment and shown as percentage of retained intensity on a log scale. A dash indicates that the protein was not detected.

Azurophilic granule proteins account for 38% of the retained protein intensity in human neutrophils (29% and 48% in the two preparations) but only 5% in mouse and 5% in rat (Fig. 4c). Histones contribute 10% in human, 28% in mouse and 7% in rat, and the cytosolic S100 alarmins 7%, 6% and 12%, respectively. Specific granule proteins account for 4%, 9% and 6%, placing the rat between human and mouse, and gelatinase granule and secretory vesicle proteins for 2%, 2% and 4%. The larger share of unassigned proteins in rat (59%, compared with 29% in human and 43% in mouse) is consistent with the less complete functional annotation of the rat proteome.

Despite these quantitative differences, the identity of the detected proteins overlaps substantially. Of 5,165 proteins detected in both preparations of at least one species, 1,400 were shared by all three species, 802 by mouse and rat only, 461 by human and mouse only and 61 by human and rat only, while 1,901 were detected only in mouse, 285 only in rat and 255 only in human (Fig. 4d). Quantitative concordance was moderate for every pair, with a Spearman rho of 0.54 for rat versus human (n = 2,305 shared proteins), 0.61 for rat versus mouse (n = 3,235) and 0.58 for mouse versus human (n = 2,667) (Fig. 4e). MPO lay close to the diagonal in all three comparisons. The α-defensins, detected in human and rat but not in mouse, accounted for 0.2–0.4% of the retained intensity in rat compared with 16–35% in human.

Finally, a curated heatmap of canonical neutrophil effectors organized by granule compartment showed that the core machinery is conserved across all three species, including MPO, ELANE, CTSG, the NADPH oxidase subunits (CYBB, CYBA, NCF1, NCF2, NCF4 and RAC2) and the S100 alarmins S100A8 and S100A9 (Fig. 4f). Species-restricted features were concentrated in the azurophilic and specific granule compartments. AZU1, BPI and S100A12 were detected only in human, PRTN3 was markedly less abundant in both rodents, α-defensins were detected in human and rat but not in mouse, and the rodent-specific NGP was present in mouse and rat. Chil3 was abundant only in mouse. Lactoferrin was abundant in human and mouse but barely detectable in rat (0.01% or less of the retained intensity), whereas other specific granule proteins, including Lcn2, Camp, Mmp8 and lysozyme, were readily detected. Together, these data place the rat neutrophil proteome between those of mouse and human. It shares with mouse rodent-specific features such as NGP and low PRTN3, and correlates slightly more closely with mouse than with human, but shares with human the expression of α-defensins, which the mouse lacks.

## Discussion

Murine neutrophils express no α-defensins, carry 20–50% of the MPO content of human cells and generate correspondingly less HOCl, and they handle *C. albicans* comparably as MPO-deficient human neutrophils do (7). Here we characterized rat peripheral blood neutrophils as an alternative. We established a purification protocol, benchmarked the oxidative burst, NET release and bacterial killing, compared the rat neutrophil proteome with mouse and human, and showed that stimulated rat neutrophils chlorinate their own α-defensins, similarly as human neutrophils.

Of the purification strategies compared, only a two-layer Percoll gradient with a hyperosmotic lower cushion combined acceptable purity with low pre-activation and compatibility with live-cell imaging. Immunomagnetic positive selection, convenient in other species, proved unsuitable because rat neutrophils phagocytose the beads, which activates the cells and leaves them carrying a cargo that precludes imaging. Negative selection with the depletion cocktails available for rat achieved high purity only at the cost of losing a substantial fraction of the neutrophils. A brief hypotonic lysis on ice was tolerated and removed most residual erythrocytes. The principal residual impurity is eosinophilic. Differential counts gave ∼11% eosinophils, consistent with the higher eosinophil frequency of rat blood, and this contamination is detectable in the proteomic data as Prg2 and Epx signal.

Rat neutrophils generated HOX robustly in response to *C. albicans*, *S. aureus* and exogenous H_2_O_2_, but responded only weakly to PMA. Luminol chemiluminescence was correspondingly dependent on exogenous peroxidase. When H_2_O_2_ was supplied directly, bypassing the oxidase, APF fluorescence saturated within minutes, showing that the cells convert H_2_O_2_ into HOX efficiently when substrate is not limiting. Rat neutrophils are therefore constrained in the H_2_O_2_ flux their endogenous oxidase can generate, not in their capacity to generate MPO-dependent hypohalous acids.

The same limitation plausibly explains the altered NET stimulus hierarchy. In human neutrophils PMA is the canonical NET inducer and its activity depends on MPO (4, 16). In rat cells PMA was the weakest of the three stimuli tested, while H_2_O_2_ and *C. albicans* were considerably more potent. Stimuli that supply oxidant directly, or that trigger phagocytosis and local HOX production at the phagosome, thus bypass the bottleneck that limits the response to PKC activation alone. NET protocols should accordingly not be transferred unmodified from human or mouse cells to the rat, since PMA concentrations optimized elsewhere will underreport NET formation in this species. Rat neutrophils killed *S. aureus* efficiently, and DPI increased bacterial survival ∼2.4-fold, confirming a NOX2-dependent component.

The proteomic comparison places the rat between mouse and human. Its neutrophil proteome is rodent-like in composition, sharing NGP and low PRTN3 with mouse and correlating slightly more closely with mouse than with human, but it shares with human the expression of α-defensins, which are absent from mouse. Their prominence in rat neutrophils is also supported by the earlier characterization of rat neutrophil defensins (13), by the granular NP-1 staining and by α-defensins being the dominant chlorinated species. Furthermore, PRTN3 was markedly less abundant in both rodents than in human, and lactoferrin was barely detectable in rat despite robust detection of other specific granule proteins, which will require confirmation by an orthogonal method.

Open-modification searching of *C. albicans*-stimulated rat neutrophils returned Defa as the highest-scoring chlorinated protein by a wide margin, recapitulating what we previously observed in human neutrophils, where MPO-derived hypohalous acids halogenate HNP1-3 on tyrosine (11). Defensin halogenation is therefore a conserved output of the neutrophil oxidative program, consistent with the live-imaging data, which show HOX generation concentrated at sites of fungal contact.

Taken together, three observations argue that for a definable class of question the rat is the better model. First, rat neutrophils express α-defensins, whereas the mouse expresses none, and these peptides account for nearly half of the protein content of the human azurophilic granule (7, 9, 10). Second, rat neutrophils halogenate those defensins on microbial challenge, reproducing the modification we characterized in human cells (11), a reaction that cannot occur in the mouse for want of substrate. Third, where mouse neutrophils kill *C. albicans* poorly and fail to prevent filamentation, behaving like MPO-deficient human cells (7), rat neutrophils mount a rapid HOX response to the same organism, focused at the site of contact, and release NETs in response to it. For studies of MPO-derived oxidants, defensin biology and their intersection, the rat supplies the missing substrates in an animal that is now genetically tractable (12).

Combined with the increasing accessibility of rat genetics and with established rat models of sepsis and acute lung injury, these data provide a validated protocol and a molecular baseline for the use of rat neutrophils.

## Methods

### Chemicals

All reagents were purchased from common vendors of laboratory reagents, such as Sigma-Aldrich, Thermo Fisher Scientific or VWR Deutschland, unless otherwise stated.

### Animals

Housing of rats was approved by the Berlin state authority Landesamt für Gesundheit und Soziales (ZH122). All procedures were performed in accordance with the relevant guidelines and regulations, and the study is reported in accordance with the ARRIVE guidelines. Rats were obtained from Envigo and kept at the Max Planck Institute for Infection Biology in individually ventilated cages on a 12 h light/12 h dark cycle with food and water ad libitum. Male and female Sprague-Dawley rats aged 10–14 weeks were deeply anesthetized with isoflurane, and blood was collected by terminal cardiac puncture into EDTA.

### Human blood donors

Peripheral blood was obtained from healthy adult volunteers. The study was approved by the ethics committee of the Charité – Universitätsmedizin Berlin, Germany (approval number EA1/0104/06). All methods were carried out in accordance with the relevant guidelines and regulations. All experiments involving human blood were performed in accordance with the Declaration of Helsinki. Informed consent was obtained from all subjects prior to blood donation. All donors were adults, so consent from a legal guardian was not required. The number of independent donors analyzed in each experiment is stated in the corresponding figure legend.

### Isolation of rat neutrophils

EDTA-anticoagulated rat blood was diluted 1:1 in 0.9% (w/v) NaCl and layered onto a discontinuous two-step Percoll (GE Healthcare/Cytiva) gradient consisting of 69% isotonic Percoll (stock A) over 86–89% hypertonic Percoll (stock B). Stock A was prepared from nine parts Percoll and one part 10× PBS, and stock B from 8.8 parts Percoll and 1.2 parts 10× PBS, giving 395 mosmol/kg. Gradients were centrifuged at 700 × g for 40 min at 20°C without brake. Mononuclear cells were recovered at the plasma/69% interface and granulocytes as a discrete band at the 69%/86–89% interface, while erythrocytes pelleted. The granulocyte fraction was harvested, and residual erythrocytes were removed by a brief hypotonic lysis in nine parts ultrapure water on ice for 5 s. Lysis was stopped by adding one part 10× PBS, followed by washing in 1× PBS and centrifugation at 300 × g for 10 min. Cells were counted with a CASY cell counter (OMNI Life Science) and resuspended in RPMI-1640 (Gibco).

For the comparison in Table 1, dextran sedimentation, single-step gradient media, commercial positive-selection kits adapted as negative selection to rat blood with a custom antibody panel, and immunomagnetic positive selection were performed in parallel according to the manufacturers’ instructions, using HetaSep aggregation medium, EasySep Buffer and the APC positive selection Kit II (all from Stemcell). Each method was scored for granulocyte purity, yield per milliliter of whole blood, erythrocyte carry-over, viability and spontaneous activation.

### Isolation of human neutrophils

Human neutrophils were isolated by a two-step density separation as described previously (17). Briefly, freshly drawn peripheral blood was layered on an equal volume of Histopaque 1119 (Sigma-Aldrich) and centrifuged at 800 × g for 20 min. The mononuclear and neutrophil layers were collected separately, washed with PBS containing 0.2% human serum albumin (HSA) and pelleted at 300 × g for 10 min. The neutrophil pellet was resuspended in PBS with 0.2% HSA, layered on a discontinuous Percoll gradient (85% to 65% in 2 ml layers) and centrifuged at 800 × g for 20 min. The neutrophil band was collected, washed and counted as above.

### Isolation of mouse neutrophils

Mouse breeding and isolation of peritoneal neutrophils were approved by the Berlin state authority Landesamt für Gesundheit und Soziales. Mice were bred at the Max Planck Institute for Infection Biology, housed under specific pathogen-free conditions on a 12 h light/12 h dark cycle and fed ad libitum. C57BL/6 wild-type mice aged 10–12 weeks were injected intraperitoneally with 1 ml of 7% casein solution in the evening and again 12 h later, the next morning. Three hours after the second injection, mice were euthanized by rapid cervical dislocation, and peritoneal neutrophils were isolated as previously described (18).

### Differential counts and viability

Cytospins were prepared from 1,000 cells at 72 × g (800 rpm) for 5 min (Shandon Cytospin), air-dried and stained with May-Grünwald-Giemsa. Differential counts were performed by light microscopy on 3 independent preparations from 4 animals, scoring at least 200 cells per preparation. Viability was assessed on the same preparations by manual counting of morphologically intact cells versus cells showing apoptotic or NET morphology.

### Microbial culture

*Staphylococcus aureus* strain USA300 was inoculated into tryptic soy broth (TSB) and grown at 37 °C for 18 h with shaking, passaged into fresh TSB and grown for ∼2 h to mid-logarithmic phase, harvested by centrifugation (2,000 × g, 5 min), washed twice in RPMI-1640 supplemented with 5 mM HEPES (pH 7.4) and adjusted by absorbance at 600 nm. *Candida albicans* (clinical isolate SC5314) was maintained on yeast-peptone-dextrose (YPD) agar. A single colony was grown in YPD broth for 18 h at 37 °C, sub-cultured for a further 4 h, washed twice in PBS and quantified by absorbance at 600 nm and hemocytometer counting (19). For live imaging, an RFP-expressing *C. albicans* strain was used (20). Multiplicities of infection are stated for each experiment.

### Total ROS measurement

Total ROS production was measured by luminol-amplified chemiluminescence. Neutrophils (1 × 10^5^ per well) were equilibrated in bicarbonate-free medium (Seahorse XF medium, Agilent) for 25 min in a CO_2_-free incubator, loaded with luminol (50 µM) with or without horseradish peroxidase (2.5 U/ml), and stimulated with PMA (50 nM). Luminescence was recorded on a Fluoroskan Ascent microplate reader at 37 °C for up to 2 h. Rat and human neutrophils were assayed in parallel on the same plate.

### Detection of hypohalous acids

Hypohalous acid production was measured with the HOX-sensitive probe 3’-(p-aminophenyl)-fluorescein (APF, 5 µM) (21). Loaded neutrophils (1 × 10^5^ per well) were stimulated with PMA (50 nM), *C. albicans* (MOI 5) or exogenous H_2_O_2_ (1 or 2 mM), and unstimulated cells served as controls. Kinetic fluorescence was recorded on a Fluoroskan Ascent microplate fluorometer (excitation 488 nm, emission 550 nm) at 37 °C over 120 min.

### Induction and quantification of NET formation

Purified neutrophils were seeded at 1 × 10^5^ cells per well in 96-well plates for quantification of NET formation, or in microSlide 8-well ibiTreat dishes (ibidi) for immunofluorescence and live imaging. NETs were induced with H_2_O_2_ (1 mM), live *C. albicans* (MOI 10), PMA (50 nM) or LPS (25–50 µg/ml). Released extracellular DNA was quantified kinetically with the cell-impermeant dye SYTOX Green (500 nM) on a Fluoroskan microplate reader at 37 °C (504/523 nm) for 6 h (22). NET release is expressed as fold change over unstimulated cells at the same time point.

### Bacterial killing assay

Neutrophils (1 × 10^5^) were infected with *S. aureus* at MOI 5 in RPMI-1640 with 5 mM HEPES and incubated at 37 °C for 60 min, with or without the NADPH oxidase inhibitor diphenyleneiodonium (DPI, 1 µM) added 20 min before infection. Cells were lysed with water, and surviving bacteria were enumerated by serial dilution and plating on TSA plates, with colonies counted after overnight incubation at 37 °C. Rat and human neutrophils were assayed in parallel, and each symbol in Fig. 2g represents one independent experiment.

### Immunofluorescence

Neutrophils were seeded on glass-bottomed dishes, stimulated as indicated, fixed with 2% paraformaldehyde for 30 min, permeabilized with 0.1–0.5% Triton X-100 and blocked in PBS containing normal donkey serum, cold-water-fish gelatin and BSA. Cells were stained overnight at 4 °C with antibodies against the rat α-defensin NP-1 (anti-α-defensin 1 [2D2], Novus Biologicals NBP2-75406, 1:5000) and myeloperoxidase (Dako A0398 and Millipore 475915, 1:2000), followed by Alexa Fluor-conjugated secondary antibodies (Life Technologies). DNA was counterstained with Hoechst 33258. Images were acquired on a Leica SP8 confocal microscope and processed in ImageJ.

### Live-cell imaging

Neutrophils were seeded in microSlide 8-well ibiTreat dishes (ibidi) in RPMI-1640 with 5 mM HEPES and imaged at 37 °C. For HOX imaging, cells were loaded with APF (5 µM) and challenged with RFP-expressing *C. albicans* (MOI 5), and images were acquired every 30 s over 120–180 min. For NET imaging, cells were stimulated with *S. aureus* (MOI 10) in the presence of SYTOX Green (500 nM) and imaged every 15 min for 3 h. Imaging was performed on a ZEISS AxioObserver LSM880 with a Plan-Apochromat 20×/0.8 objective. Time to first NET release and the proportion of NETting cells were scored manually from the movies in 3 independent experiments.

### Sample preparation and LC-MS

For the cross-species comparison, neutrophils from two independent preparations per species were lysed and proteins were separated by SDS-PAGE. Each lane was cut into four slices, proteins were digested in gel with trypsin, and the peptides from the four slices of each lane were pooled before analysis. For the open-modification search, neutrophil pellets were lysed and digested with trypsin using either filter-aided sample preparation (FASP) (23) or SP3 (24), as previously described. Tryptic peptides were analyzed on two LC-MS platforms. For both systems, buffer A was 0.1% formic acid in water and buffer B was 80% acetonitrile with 0.1% formic acid.

Peptides for the open-modification search were analyzed by data-dependent acquisition (DDA) using nano-flow separation on an Ultimate 3000 RSLCnano system coupled to a Q Exactive Plus mass spectrometer (Thermo Fisher Scientific) operated in DDA mode. Peptides were concentrated on a trapping column (PepMap C18, 5 mm × 300 µm, 5 µm, 100 Å) and separated on an analytical column (nanoAcclaim PepMap C18, 75 µm i.d. × 250 mm, 2 µm, 100 Å) at 40 °C.

Peptides for the cross-species comparison were analyzed by data-independent acquisition (DIA) on a microflow Vanquish Neo UHPLC system coupled to an Orbitrap Astral Zoom mass spectrometer (Thermo Fisher Scientific) operated in DIA mode. Peptides were concentrated on the same trapping column and separated on a 5.5 cm µPAC column at 50°C.

### Proteomic data analysis and cross-species comparison

DDA raw files for the open-modification search were processed with MaxQuant v1.6.0.1 (25) and DIA files for the cross-species comparison with DIA-NN v2.3.1 (26), using the same FASTA files, which were the reviewed UniProt reference proteomes for rat (UP000002494), mouse (UP000000589) and human (UP000005640). MaxQuant searches were supplemented with decoys, whereas DIA-NN generated decoys internally. DIA data were searched in library-free mode, separately for each species, with all runs of a species searched together. Trypsin/P specificity was used with up to two missed cleavages, carbamidomethylation of cysteine as a fixed modification, and protein N-terminal acetylation and methionine oxidation as variable modifications. Precursor and fragment mass tolerances were set to 10 ppm and 0.02 Da for Q Exactive Plus data and to 4 ppm and 10 ppm for Astral Zoom data, respectively. The FDR was controlled at 1% at the PSM and protein level in MaxQuant and at the precursor and protein group level in DIA-NN. Protein quantities were calculated using the MaxLFQ algorithm (27) as implemented in MaxQuant and DIA-NN.

For the cross-species comparison, protein groups annotated as erythrocyte, platelet, plasma or immunoglobulin, keratin or eosinophil proteins were removed, and each remaining protein group was expressed as a percentage of the total retained intensity within its sample. Preparations in which granule and S100 proteins accounted for less than 5% of the total intensity, or non-neutrophil proteins for more than 50%, were excluded. This removed one mouse preparation dominated by keratin and albumin and one rat preparation dominated by erythrocyte and platelet proteins, leaving two preparations per species. Proteins were assigned to curated neutrophil functional modules, comprising azurophilic, specific and gelatinase or secretory vesicle granules, the S100 alarmins, histones and the cytoskeleton, and module shares were computed as the summed percentage intensity per module. Orthologues were matched on gene symbols. For rank-abundance and concordance analyses, the mean percentage across the two preparations of a species was used, with zero assigned where a protein was not detected, and for the overlap analysis a gene symbol was counted for a species if it was detected in both preparations. Because α-defensin genes are not one-to-one orthologues, all α-defensins were summed into a single entry per species for the concordance analysis. Quantitative concordance between species was assessed by Spearman correlation on log10 percentage intensities for gene symbols detected in both members of a pair.

### Open-modification searching of chlorinated peptides

To identify endogenously halogenated proteins, DDA raw files from rat neutrophils stimulated with *C. albicans* were re-processed with the MaxQuant dependent-peptide search, which assigns unexpected precursor mass shifts to confidently identified base peptides without a predefined modification list. Candidate chlorination events were retained on the basis of the mass shift corresponding to the replacement of hydrogen by chlorine (+33.9611 Da) and ranked by Andromeda score. Only peptides passing a 1% FDR at the PSM level were considered, and hits were mapped to gene symbols of the rat UniProt reference proteome.

### Statistical analysis

Statistical analyses were performed in GraphPad Prism v11 and the R statistical environment. Data are presented as mean ± s.d., with individual data points shown where applicable. N denotes the number of independent biological replicates, that is animals or donors, and is stated in each figure legend. Comparisons between groups were made by one-way ANOVA with Tukey’s multiple-comparison correction. Differences were considered significant at P < 0.05.

## Data availability

The mass spectrometry proteomics data generated in this study have been deposited in the MassIVE repository under accession number MSV000104088 (https://massive.ucsd.edu/ProteoSAFe/dataset.jsp?accession=MSV000104088) and are publicly available. All other data supporting the findings of this study are included in the article and its Supplementary Information or are available from the corresponding author upon reasonable request.

## Acknowledgements

We thank Antje Dreyer and the animal facility of the Max Planck Institute for Infection Biology for support with animal husbandry and blood collection, and the Core Facility High-Throughput Mass Spectrometry of the Charité – Universitätsmedizin Berlin for mass spectrometry support. Figure 1e was created with BioRender. We Thank Arturo Zychlinsky and Manuela Staeber for supporting this study.

## Author contributions

A.F. conceived and designed the study. U.A.A. and A.F. performed the isolation, functional and imaging experiments. M.M. and K.T.-T. performed the mass spectrometry and contributed to the proteomic data analysis. V.B. supervised the microscopy work. A.F. analyzed the data and wrote the manuscript with input from all authors. All authors reviewed and approved the final manuscript.

## Supplementary figures

**Supplementary Figure 1.**
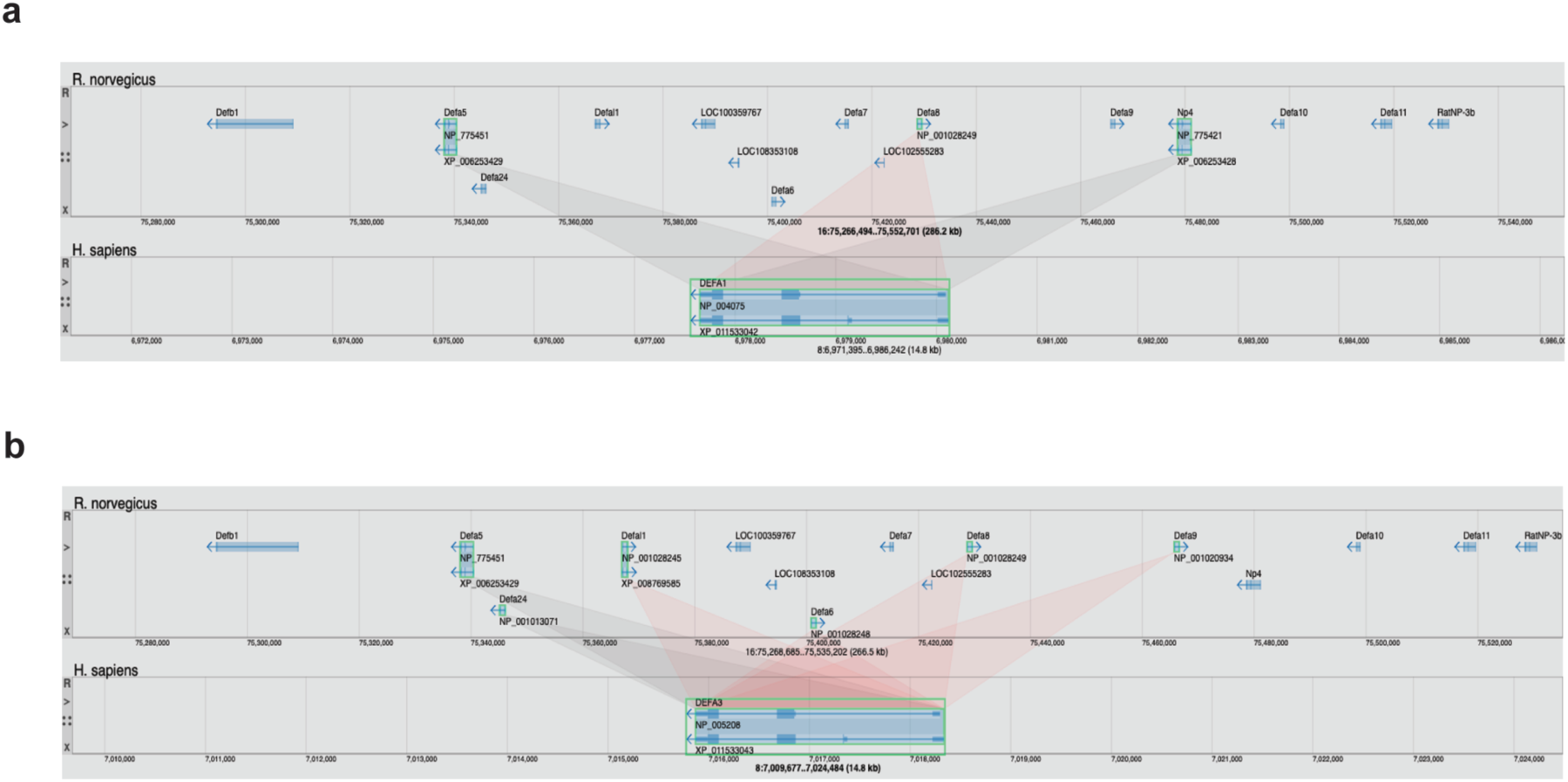
The rat α-defensin locus is syntenic with the human DEFA cluster. Comparative view of the α-defensin gene cluster in *Rattus norvegicus* (upper track) and *Homo sapiens* (lower track), generated with NCBI Genome Data Viewer. Genes are drawn as arrows indicating transcriptional orientation, with RefSeq transcript and protein accessions shown beneath each gene, and shaded ribbons connect aligned regions between the two genomes. (a) Alignment of the rat locus to human DEFA1 (NP_004075, XP_011533042). (b) Alignment of the same rat locus to human DEFA3 (NP_005208, XP_011533043). In both panels the rat cluster comprises Defb1, Defa5 (NP_775451, XP_006253429), Defa24 (NP_001013071) and Defa11 (NP_001028245, XP_008769565) together with several uncharacterized LOC entries, showing that the rat genome encodes a contiguous α-defensin cluster orthologous to the human DEFA locus.

**Supplementary Figure 2.**
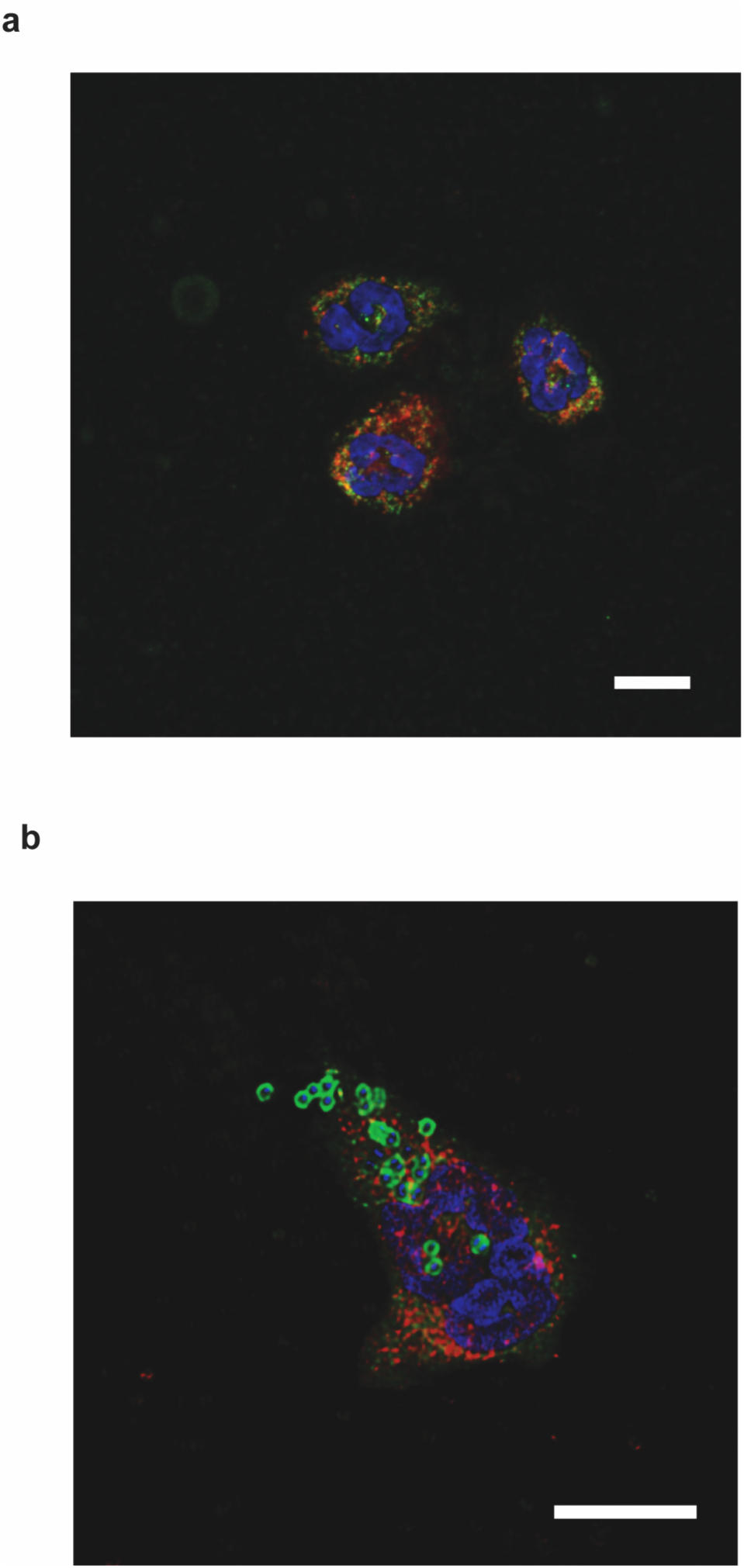
Granule organization and phagocytosis of *C. albicans* by rat neutrophils. Confocal immunofluorescence of purified rat neutrophils stained for DNA (Hoechst, blue), the rat α-defensin NP-1 (green) and myeloperoxidase (MPO, red), as in Fig. 3a,b. (a) Resting neutrophils, showing the ring-shaped to multilobed nucleus characteristic of the species and punctate cytoplasmic NP-1 and MPO granules. (b) A neutrophil 60 min after challenge with *C. albicans* (MOI 5). Phagocytosed and surface-associated *S. aureus* bacteria are outlined by NP-1 (green), while MPO (red) remains distributed through the cytoplasm, and the nucleus has spread. Scale bars, 10 µm. Images are representative of 3 independent experiments.

**Supplementary Figure 3.**
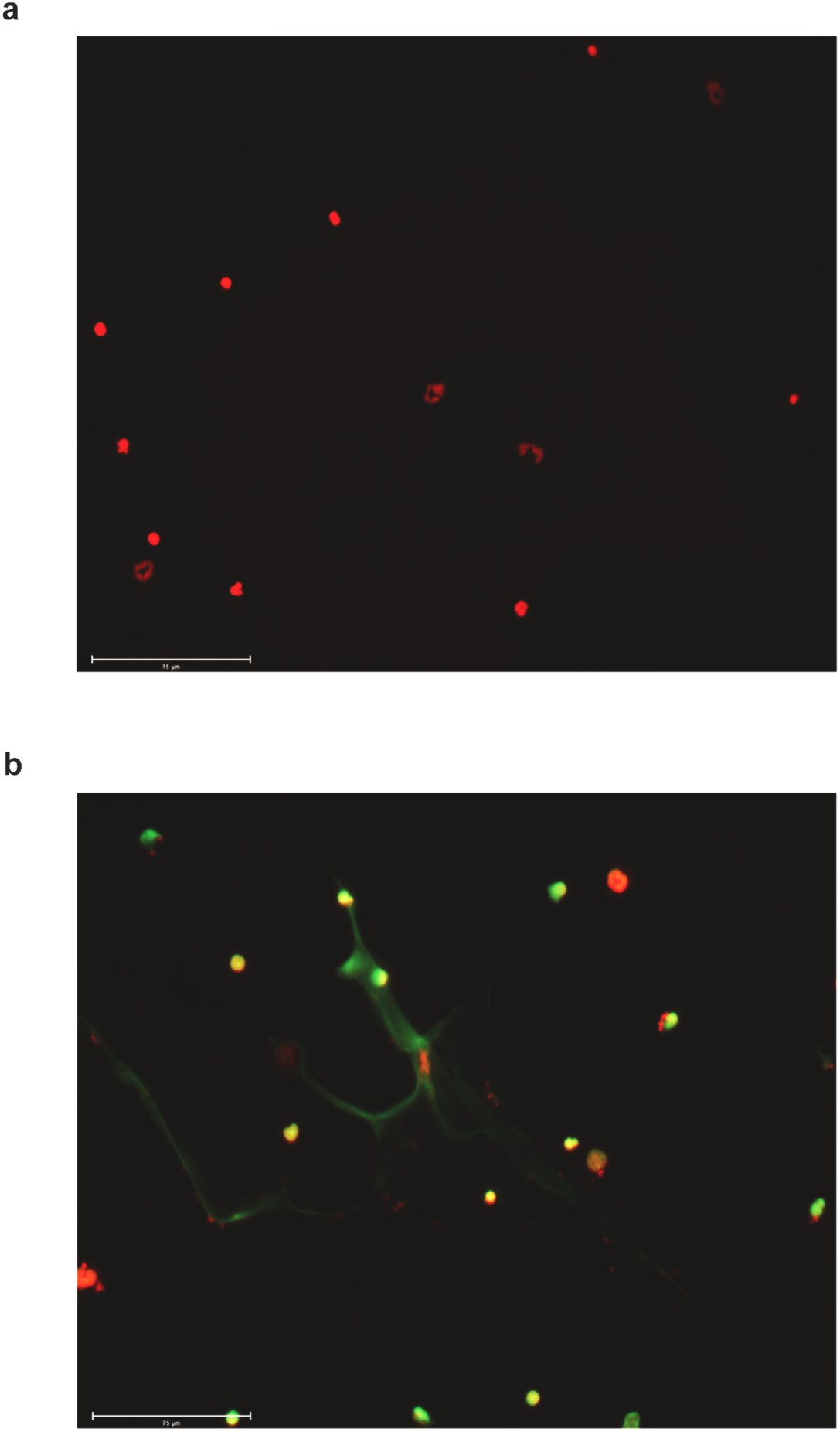
Two-color live imaging of NET release by rat neutrophils. Rat neutrophils were imaged in the presence of DRAQ5 (100 nM, red), which labels the nuclei of all cells, and the cell-impermeant dye SYTOX Green (500 nM), which enters only cells that have lost plasma membrane integrity and stains released chromatin. (a) Unstimulated neutrophils at 60 min. Nuclei are compact and exclusively red, indicating intact membranes and little spontaneous NET release. (b) Neutrophils challenged with *S. aureus* (MOI 10) at 60 min. Most nuclei are SYTOX Green-positive, shown as yellow in the overlay, and decondensed, and extensive green extracellular chromatin strands span the field. Scale bars, 75 µm. Images are representative of 3 independent experiments.

